# Survivorship bias removes a mortality-coupled delta-power signature from adult cohorts of Csnk2b-haploinsufficient mice

**DOI:** 10.64898/2026.12.14.773900

**Authors:** Xiaqing Wang, Yiting Yuan, Yixin Hu, Yuefang Zhang, Zilong Qiu

## Abstract

Preclinical phenotyping is usually cross-sectional and adult, so animals that die before sampling are missing from the measured sample, and whether this survivorship bias conceals a genuine phenotype is rarely quantified. We recorded epidural electrocorticography longitudinally in Csnk2b-haploinsufficient mice, an early-lethal model of Poirier–Bienvenu syndrome, at postnatal days 30, 60 and 90, with the cohort followed to day 150. Adult cross-sections detected only reduced relative alpha power, a broad consequence of the mutation. Longitudinal modelling uncovered elevated relative delta power confined to mutants that subsequently died, present already at day 30 and predictive of death under nested cross-validation (held-out AUC 0.828). Restricting the baseline to later survivors attenuated the delta effect from d = 1.07 to 0.62, a loss reproduced by Monte Carlo simulation. Prospective recording therefore separates mutation-general from mortality-specific traits and recovers phenotypes that survivor-only sampling erases.

## Introduction

Preclinical research on human disease relies on animal models—predominantly genetically modified mice—to establish causal mechanisms, nominate therapeutic targets and test interventions before clinical development.^1–5^ Whatever the disease area, the dominant design is a single cross-sectional sample taken at one, usually adult, age, and what is measured at that age is reported as the phenotype of the model.^1,6^ This is not a feature of one field: the same sampling logic is used across preclinical disease research, with oncology and stroke as well-documented examples.^6,7^ The design carries an assumption that is rarely stated and almost never tested: that the animals still alive at the sampling age represent the animals that entered the study, and therefore the full range of disease severity.^8,9^

The assumption is least defensible when the model kills its carriers before the planned endpoint. Premature death before the sampling age occurs across model systems—lethal alleles, seizure-associated sudden death, progressive neurodegeneration, cardiac and metabolic failure—and the animals lost are not a random subset but those in which the modelled disease progressed fastest.^6,8,10–13^ Their removal is not missing data but selection on the outcome; survivors become a stratum selected for viability rather than a sample of the genotype.^8,9,14^ The consequence is not a loss of precision but a shift in the estimate: effect sizes are attenuated, genotypes whose disease is fatal appear mild, and mechanistic work is directed towards the compensatory physiology of animals that were robust enough to survive.^6,8^ Clinical epidemiology treats survivorship bias as a distinct threat to inference rather than a data-handling problem;^9,14^ in preclinical work it is recorded, if at all, as an exclusion count.^1,6,15^

The bias is recognized in principle but seldom measured in practice. Attrition is reported inconsistently even where reporting standards are mature;^1,6,15^ selection bias is discussed as a conceptual hazard rather than estimated as a quantity;^8^ and the few attempts to quantify survivorship effects come largely from oncology.^7^ What is missing is not another demonstration that attrition occurs, but a measurement of what it costs: how much of a real genotype effect disappears with the deaths, at what mortality rate detection fails, and whether the lost phenotype can be captured before the loss. Such a measurement requires three prerequisites, spanning both the biology of the model and the capability of the assay: (1) the model must exhibit early and frequent mortality sufficient to alter statistical estimates; (2) the disease process must unfold progressively prior to death, so that a pre-death trajectory exists to be captured; and (3) the assay must be capable of longitudinal, non-terminal tracking of the target phenotype in vivo.

The first two prerequisites are biological, and they are met by a specific early-lethal line. CSNK2B encodes the β regulatory subunit of protein kinase CK2, and loss of a single allele is sufficient to cause Poirier–Bienvenu neurodevelopmental syndrome (POBINDS), a condition combining severe developmental delay and early-onset epilepsy with hypotonia and behavioural abnormalities.^16–18^ It carries a markedly elevated risk of premature death, and sudden unexpected death in epilepsy (SUDEP) is among its leading causes;^17,19,20^ mortality is thus part of the natural history of the modelled disease rather than an artefact of husbandry.^21,22^ The corresponding Csnk2b^⁺/⁻^ mouse, like other early-lethal neurodevelopmental models such as Scn1a^⁺/⁻^ and Mecp2 mutant lines,^11,12,23^ shows spontaneous seizures, detectable electrophysiological abnormalities and premature mortality that accumulates across the developmental period rather than clustering at a single age.^18^ It therefore satisfies the first two prerequisites: mortality is early and substantial, and the electrophysiological abnormality is present before death.

The third prerequisite is methodological, and it determines the choice of assay. Answering the measurement question requires repeated sampling of the same animals before attrition occurs. Juvenile mice are small and fragile, so the method must be minimally invasive and tolerate repeated use.^24,25^ Scalp EEG in growing animals suffers from variable electrode contact and attenuation across the skull; epidural ECoG, in which electrodes rest on the dura without penetrating cortex, provides a stable chronic readout of network activity in freely behaving juvenile and adult mice.^25–28^ Recording the same cohort at several ages also separates change within an animal from compositional change caused by the death of its cage-mates, which cross-sectional data cannot do.

In this work we recorded epidural ECoG in Csnk2b^⁺/⁻^ mice and wild-type (WT) littermates at postnatal day (P) 30, P60 and P90, and followed survival to P150. We asked whether adult cross-sectional sampling omits a phenotype of the more severely affected animals—those whose disease proved fatal early, death being the severity criterion that requires no ranking of heterogeneous behavioural domains—and whether such a phenotype is measurable early enough to identify animals at risk. Here we show that at both adult time points the cross-sectional comparison pointed to reduced relative alpha power as the strongest candidate signal, although at P90 it did not survive correction. Longitudinal modelling of the same cohort additionally revealed an elevation in relative delta power confined to the animals that subsequently died, already present at P30, and predictive of death under nested cross-validation in this cohort. Restricting the baseline data to later survivors reproduced the attenuation quantitatively, and simulations generalised it. Exploratory mediation placed the two signatures in different phenotypic domains—delta with somatic growth, alpha with social novelty preference—without establishing direction.

## Results

### Conventional cross-sectional analyses point to alpha power deficits

To investigate the electrophysiological phenotype of CSNK2B haploinsufficiency, we began by performing cross--sectional comparisons at adult time points using data from our longitudinal cohort (Fig. 1a). Csnk2b^+/−^ mice were generated by CRISPR-Cas9-mediated deletion of exon 3 (Fig. 1b, top). Consistent with previous reports, mutants exhibited significantly reduced survival (log-rank test, *P=0.0202\**; Fig. 1b, bottom). By P60 and P90, the mutant cohort had reached approximately 20% and 40% mortality, respectively; these ages correspond to time points widely used for adult phenotyping. Epidural recordings were obtained from two cortical sites (Fig. 1c). Both sexes were used with balanced group sizes, and no significant Genotype × Sex interaction was observed (all *P > 0.05*; Supplementary Tables 1 and 2), supporting sex pooling. We present Ch2 data in the main figures, with Ch1 results shown in Supplementary Figs. 1 and 2; the two channels yielded qualitatively consistent findings.

**Figure 1.**
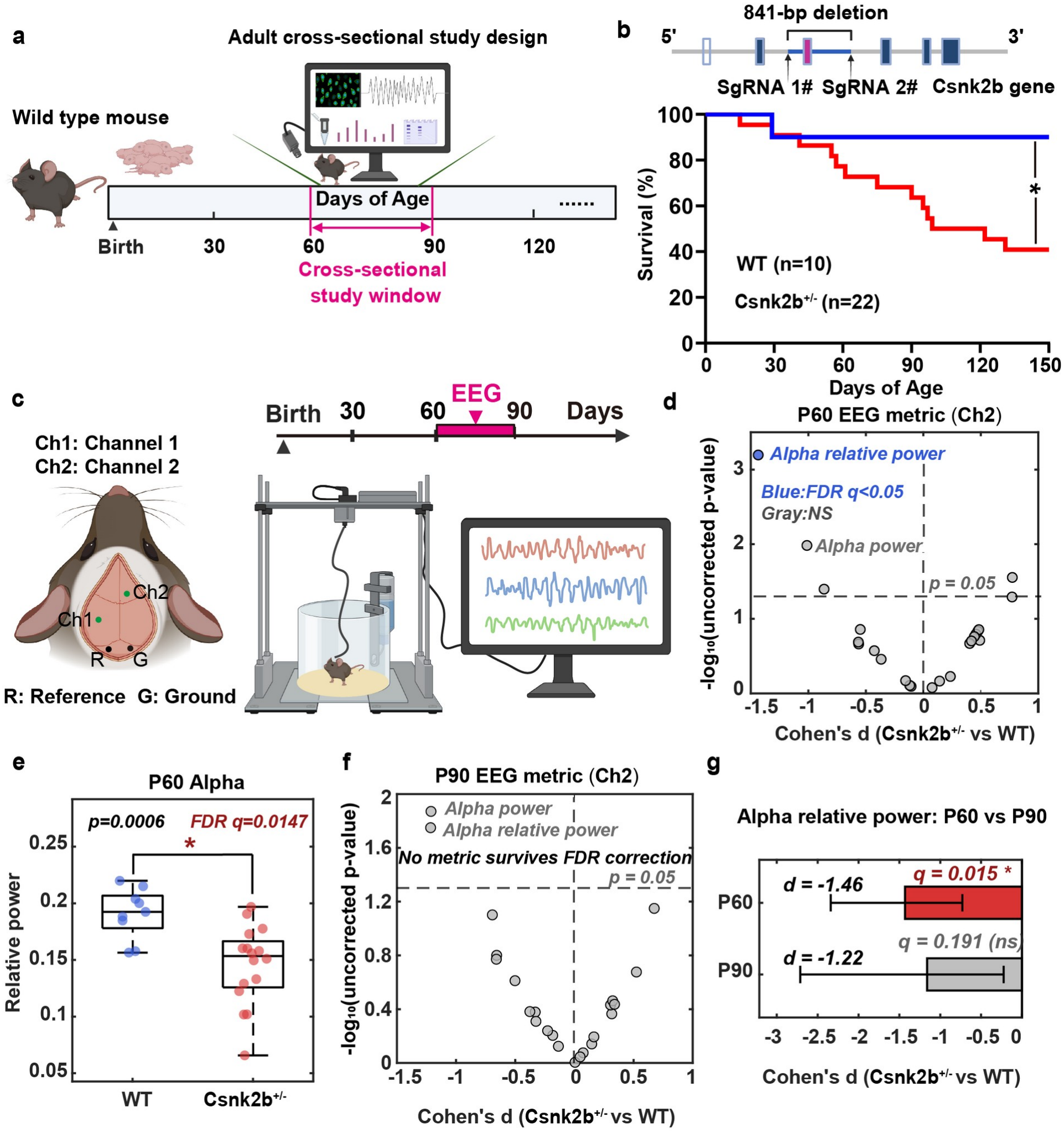
Adult cross-sectional analyses emphasize alpha power reductions in Csnk2b^+/−^ mice. a, Schematic of cross-sectional sampling within the commonly used adult phenotyping window at postnatal days (P) 60–90. b, CRISPR–Cas9-mediated deletion of Csnk2b exon 3 (top) and Kaplan–Meier survival curves for the initial mutant (n = 22) and wild-type (WT; n = 10) cohorts (bottom). By P60 and P90, the mutant cohort experienced approximately 20% and 40% mortality, respectively. (c) Epidural electrocorticography (ECoG) recording sites over the left posterior cortex, overlying the hippocampal region (Ch1), and right prefrontal cortex (Ch2); reference and ground electrodes were positioned posterior to lambda. (d) Volcano plot of 23 Ch2 ECoG metrics at P60. Blue points indicate metrics meeting Benjamini–Hochberg false discovery rate (FDR) correction at q < 0.05. (e) P60 relative alpha power in WT and mutant mice (Welch’s two-sided t-test, P = 0.0006; FDR q = 0.0147). (f) Ch2 metrics at P90; no metric met global FDR correction (all q > 0.05). (g) Relative alpha power effect sizes (Cohen’s d) at P60 and P90 with 95% bootstrap confidence intervals. Ch1 results are shown in Supplementary Fig. 1.

**Figure 2.**
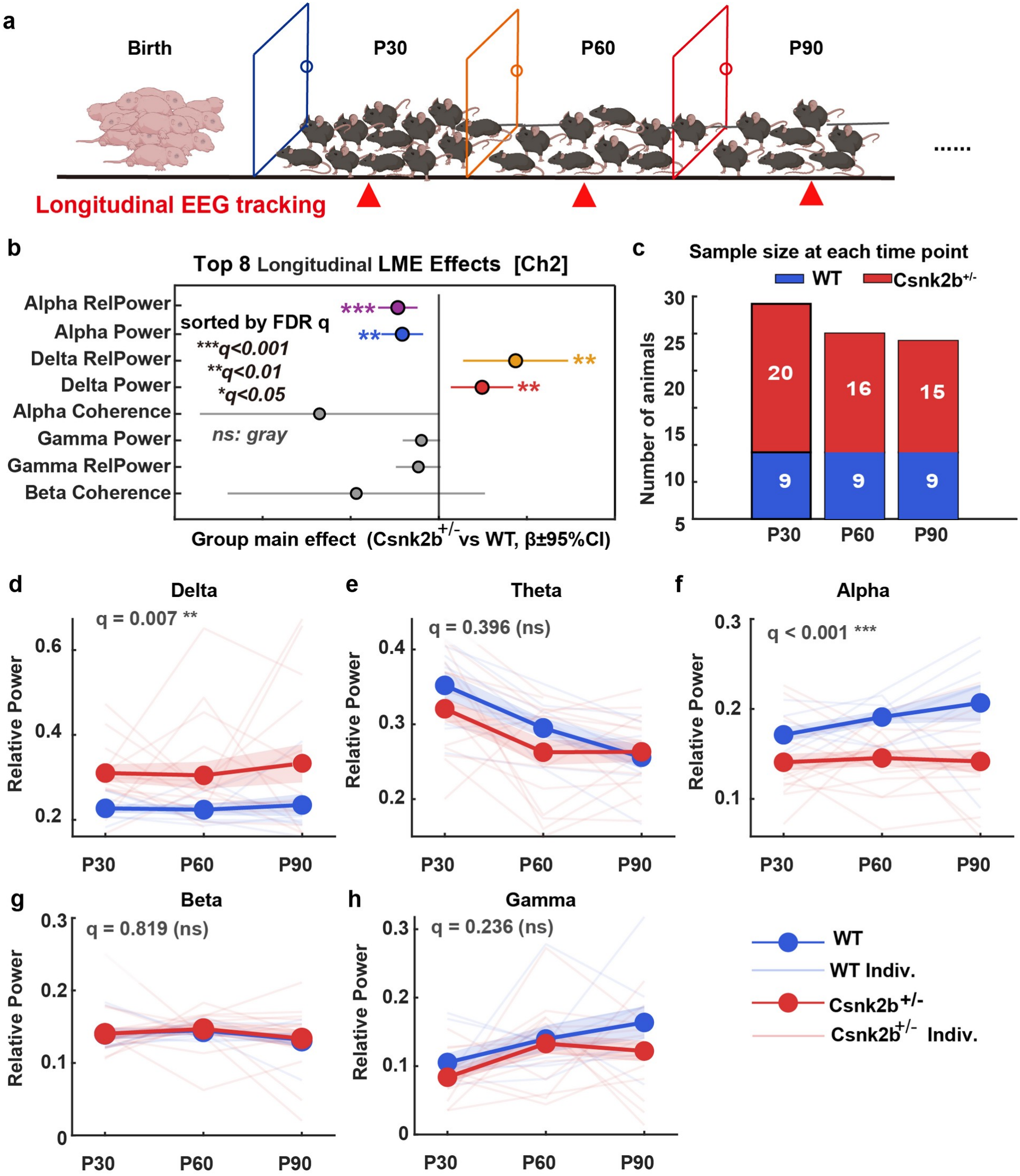
Longitudinal analyses identify delta and alpha abnormalities. a, Schematic of the longitudinal ECoG recording schedule at P30, P60, and P90. b, Forest plot of estimated genotype effects from linear mixed-effects (LME) models for the top eight ECoG metrics (ranked by FDR-adjusted q values) in Ch2. Points and error bars indicate β coefficients and 95% confidence intervals. *q < 0.05, **q < 0.01, ***q < 0.001; gray indicates nonsignificant results. c, Number of animals with usable recordings at each age (recorded animals, not survivors; see Methods); mutant recordings declined from 20 at P30 to 15 at P90. d–h, Longitudinal trajectories of relative delta (d), theta (e), alpha (f), beta (g), and gamma (h) power in WT (blue) and mutant (red) mice. Thick lines and shading represent group means and SEM, respectively; faint lines indicate individual animal trajectories. Model-derived q values are shown for the Group main effect. Ch1 results are provided in Supplementary Fig. 1.

For the P60 cross-sectional analysis, we compared ECoG metrics between mutant and wild-type (WT) animals alive at P60. Among the 23 tested metrics, only relative alpha power remained significant after Benjamini–Hochberg FDR correction (q < 0.05; Fig. 1d). Specifically, surviving mutants showed a significant reduction in relative alpha power compared with WT (P = 0.0006, q = 0.0147, Cohen’s d = −1.46; Fig. 1e). An analogous cross-sectional analysis at P90 revealed a consistent trend: relative alpha power showed the most prominent reduction (uncorrected P < 0.05, d = −1.22; Fig. 1f, g), although no metric survived global FDR correction at this later time point.

Together, cross-sectional sampling restricted to adult survivors identified alpha power reduction as the primary detectable phenotype. However, this raises a fundamental concern: because a substantial fraction of high-risk mutants die before these adult sampling windows, the surviving subset may not represent the full spectrum of genotype-associated pathophysiology, least of all the fatal end of that spectrum. To capture physiological signals from animals that would otherwise be excluded from such cross-sectional assessments, we leveraged the full serial longitudinal dataset.

### Unbiased longitudinal tracking further identifies elevated delta power

To accommodate non-random missing data arising from premature death, we fitted Linear Mixed-Effects (LME) models. Unlike methods that require complete repeated measures, LME retains every valid recording obtained before an animal’s death, thereby mitigating survivorship bias. The number of mutants with usable recordings declined from 20 at P30 to 15 at P90 (Fig. 2c).

In stark contrast to the adult cross-sectional analyses, this LME analysis across all 23 metrics (Ch2) revealed a richer phenotypic profile (Fig. 2b). While the reduction in relative alpha power remained robust across the developmental time course (β = −0.046, FDR q = 0.0001; Fig. 2b, f), longitudinal modelling additionally unmasked a marked elevation in relative delta power (β = +0.087, q = 0.006) and absolute delta power (β = +0.049, q = 0.008), a phenotype entirely hidden in adult cross-sectional subsets. No significant Group × Time interactions were observed (all P > 0.05), indicating these electrophysiological differences were stable across the sampled developmental window. These alterations were band-specific; for theta, beta, and gamma relative power, no significant main effects of genotype were detected after FDR correction (all q > 0.05; Fig. 2e, g, h).

### Retrospective stratification shows delta elevation is concentrated in future non-survivors

To identify the subpopulation responsible for the delta elevation, we retrospectively stratified Csnk2b^+/−^ mutants into survivors (SV, n = 9) and non-survivors (NS, n = 11) based on survival status at P150 (Fig. 3a).

**Figure 3.**
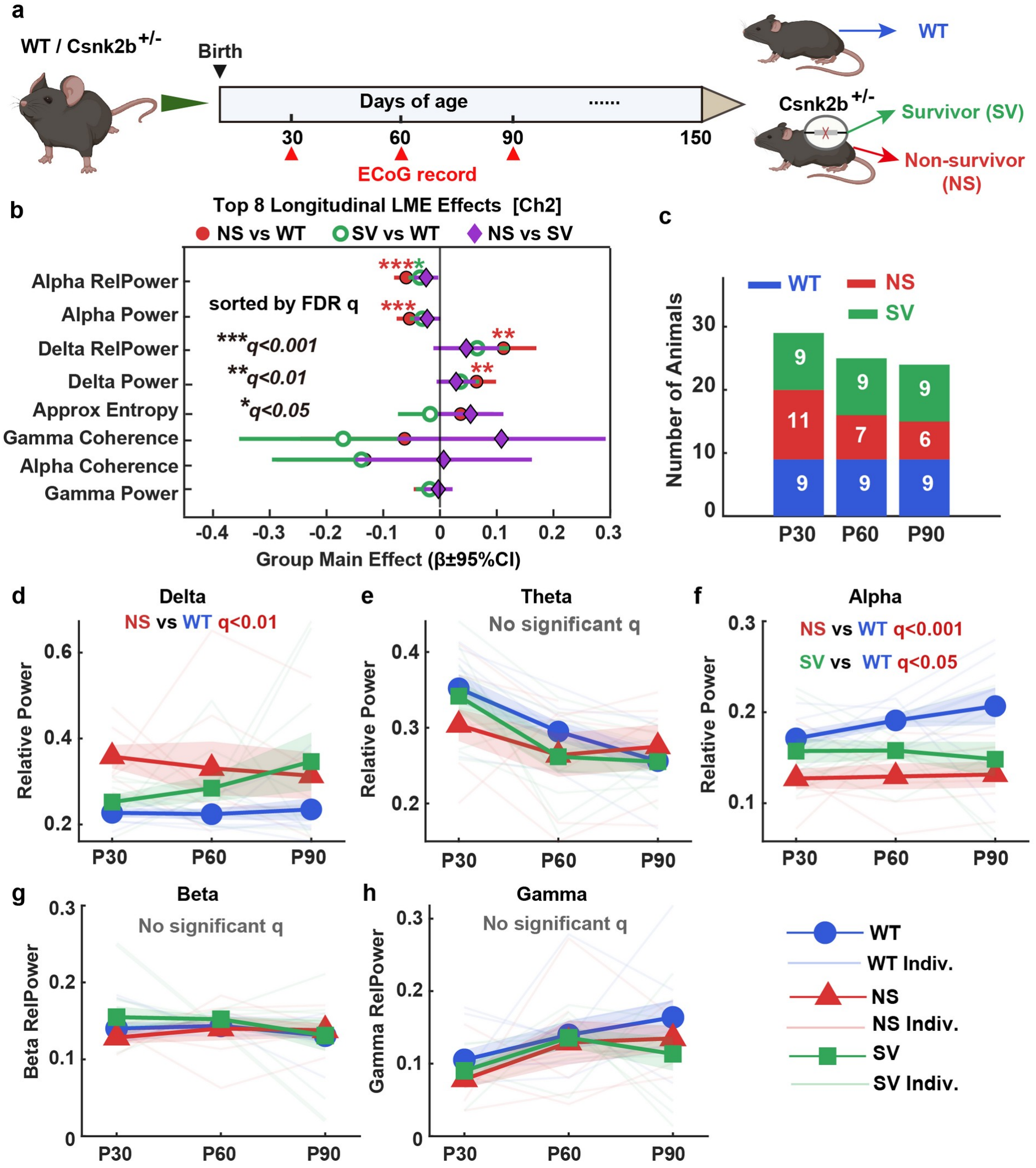
Retrospective stratification associates elevated delta power primarily with future non-survivors. a, Experimental design. Mice recorded at P30, P60, and P90 were retrospectively stratified based on survival to P150 into mutant survivors (SV, n = 9) and non-survivors (NS, n = 11). b, Linear mixed-effects estimates for the eight displayed Ch2 ECoG metrics, comparing NS vs. WT (red circles), SV vs. WT (green open circles), and NS vs. SV (purple diamonds). Points and error bars indicate β coefficients and 95% confidence intervals. *q < 0.05, **q < 0.01, ***q < 0.001 after Benjamini–Hochberg FDR correction. c, Number of animals contributing recordings at each age. d–h, Longitudinal trajectories of relative delta (d), theta (e), alpha (f), beta (g), and gamma (h) power. Thick lines and shading indicate means and SEM; faint lines indicate individual trajectories. Relative delta power was elevated in NS compared with WT mice, whereas relative alpha power was reduced in both mutant subgroups relative to WT.

Relative delta power was elevated in non-survivors compared with WT littermates (q < 0.01; Fig. 3b, d). No significant difference in relative delta power was observed between non-survivors and mutant survivors, and mutant survivors did not differ significantly from WT littermates. This pattern indicates that elevated delta activity is specific to animals with subsequent mortality; however, these data do not establish that delta oscillations directly cause premature death. In contrast, relative alpha power was reduced in both mutant subgroups compared with WT: non-survivors exhibited a more pronounced reduction (q < 0.001), while survivors showed a mild but statistically significant decrease (q < 0.05; Fig. 3b, f). This supports the interpretation that alpha suppression is a broad neurophysiological consequence of CSNK2B haploinsufficiency, rather than a specific marker of impending death.

Notably, separation between eventual survivors and non-survivors was most apparent at P30 and diminished toward P90. Because later recordings can only be obtained from animals alive at those ages, this reduced separation likely reflects survivor selection rather than progressive phenotypic change within individual animals. We therefore restricted all subsequent prognostic modelling to P30 recordings.

### Survivor-based restriction attenuates genotype effect sizes and biases cross-sectional detection

To disentangle age-related developmental changes from compositional shifts caused by attrition, we performed sequential subset-restriction analysis. We chose P30 as the baseline anchor because the cohort was fully intact at this early time point and free of phenotype-driven dropout. As the survival filter became more stringent (Fig. 4a), the apparent genotype effect sizes decreased progressively for both delta and alpha signals (Fig. 4b). As a control, alpha power attenuated in parallel (from d = 0.84 to 0.41) —alpha is reduced across the whole cohort and is not stratified by outcome—whereas delta power was selectively elevated in future non-survivors (Fig. 3). The pronounced shrinkage of the delta effect size (from d = 1.07 to 0.62) therefore directly reflects the removal of a mortality-associated biological signal. This empirical attenuation demonstrates that adult cross-sectional sampling can systematically underestimate true phenotypic differences by excluding high-risk individuals before measurement.

**Figure 4.**
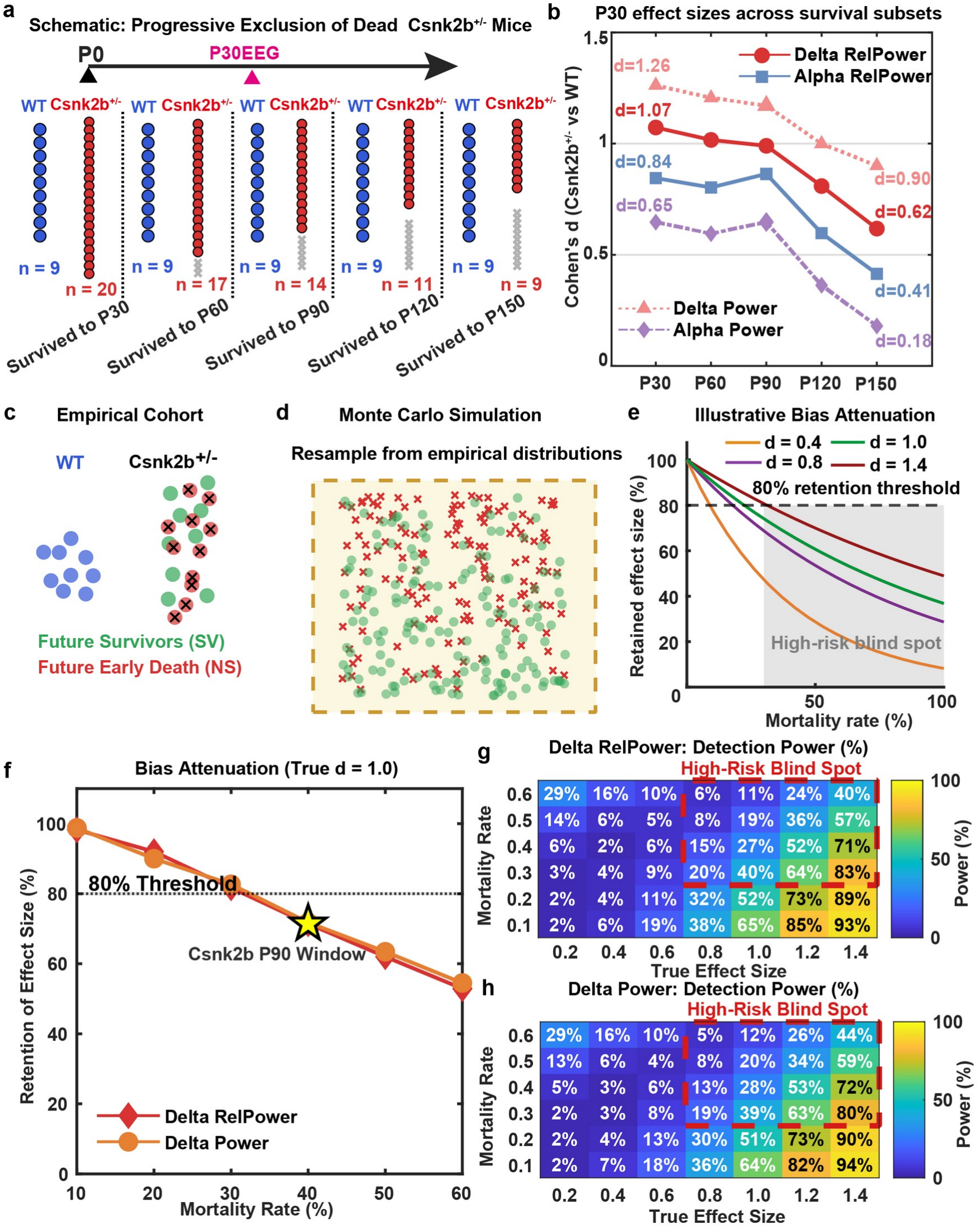
Survivorship restriction attenuates genotype effect sizes and biases cross-sectional detection. a, Schematic illustrating the progressive exclusion of deceased Csnk2b^+/−^mice. The wild-type (WT) group (n = 9) remains unchanged, while the mutant cohort is sequentially restricted to animals surviving to P30, P60, P90, P120, and P150. All EEG measurements are anchored to the complete P30 baseline cohort to disentangle developmental EEG changes from compositional bias caused by differential survival. b, Empirical Cohen’s d effect sizes for delta and alpha power across survival-restricted subsets. Restricting analysis to only P150 survivors reduces the P30 effect size of delta relative power from d = 1.07 to 0.62, and alpha relative power from d = 0.84 to 0.41. c, Schematic of the empirical cohort stratification: WT mice, mutant survivors (SV) and non-survivors (NS) subgroups within the Csnk2b^+/−^population. d, Workflow for Monte Carlo simulation: virtual cohorts are generated by resampling from empirical P30 phenotypic distributions, with phenotype-coupled mortality risk assigned to recapitulate survivor selection. e, Theoretical attenuation curves showing retained effect size as a function of mortality rate for a range of ground-truth effect magnitudes (d = 0.4, 0.8, 1.0, 1.4). The 80% effect-retention threshold and the “high-risk blind spot” are annotated. f, Simulated effect retention for delta relative power and delta power under a ground-truth effect of d = 1.0. The yellow star marks the ∼40% mortality of the P90 sampling window on the simulated attenuation curve in the Csnk2b^+/−^model; the corresponding empirical restriction series is shown in (b). g,h, Heatmaps of statistical detection power across varying true effect sizes and mortality rates for delta relative power (g) and delta power (h). Blue dashed boxes delineate the high-risk blind spot, where detection probability drops rapidly even for moderate-to-large biological effects.

Using the empirical P30 distributions and subgroup structure (Fig. 4c), we assigned mortality risk coupled to the delta phenotype and repeatedly sampled virtual cohorts (Fig. 4d). This simulation recapitulated the survivor-selection process and evaluated how effect retention and statistical detection power vary across mortality rates and underlying true effect sizes. Fig. 4e shows attenuation curves for ground-truth effect sizes (d = 0.4, 0.8, 1.0, 1.4); the 80% retention threshold and resulting high-risk blind spot are annotated. For a true effect of d = 1.0, simulated retention for delta power fell below the 80% threshold at roughly 40% mortality (Fig. 4f); in the observed restriction series the same threshold was crossed later, between P90 and P120, when 8 and 11 of the 22 mutants had been lost, respectively (Fig. 4b). Furthermore, detection-power heatmaps (Fig. 4g, h) reveal a broad blind spot: even for moderate-to-large true effects (d = 0.8), detection probability rapidly falls below 50% once mortality exceeds approximately 30%.

### P30 delta relative power predicts ultimate mortality

Building on the early phenotypic divergence identified in Fig. 3, we tested whether P30 spectral metrics could serve as early prognostic markers for subsequent mortality in Csnk2b^+/−^ mice. At P30, future non-survivors (NS) exhibited significantly higher relative delta power than both WT littermates and future survivors (SV; P < 0.001 and P < 0.01, respectively; Fig. 5b), whereas SV mice did not differ significantly from WT. By contrast, P30 relative alpha power lacked this discriminatory specificity (Fig. 5c).

**Figure 5.**
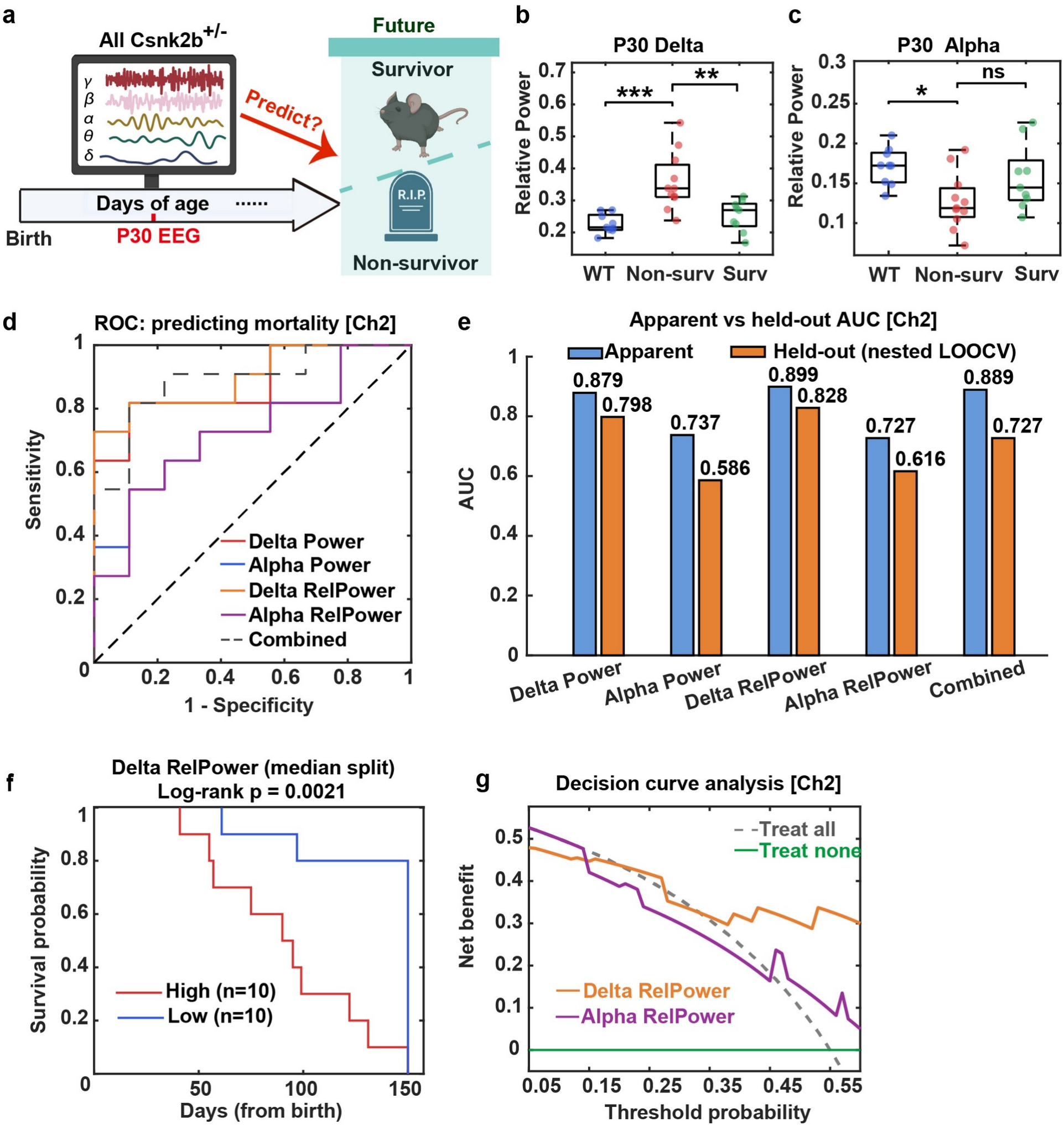
P30 delta relative power predicts subsequent mortality in Csnk2b^+/−^mice. a, Schematic of the prognostic study design: P30 was selected as the anchor time point because the cohort remains intact at this age, enabling early risk stratification to extend the therapeutic window before irreversible neural network dysfunction and overt mortality. b,c, Distribution of relative delta power (b) and relative alpha power (c) at P30 across wild-type (WT), survivors (SV) and non-survivors (NS) Csnk2b^+/−^ mice. d, Receiver operating characteristic (ROC) curves for mortality prediction using P30 EEG spectral features recorded from channel Ch2. e, Apparent and held-out AUC estimated by nested leave-one-out cross-validation (nested LOOCV), implemented to reduce overfitting in this small cohort. Relative delta power achieved the highest cross-validated predictive performance among the tested spectral features. f, Kaplan–Meier survival curves stratified by the median split of P30 delta relative power (log-rank P = 0.0021). g, Decision-curve analysis comparing the net benefit of the delta relative-power model and the alpha relative-power model across a range of risk thresholds, against “treat-all” and “treat-none” reference strategies.

Within the mutant cohort (11 NS and 9 SV), P30 relative delta power yielded the highest apparent discriminative accuracy for subsequent mortality, with an apparent AUC of 0.899 in Ch2 (Fig. 5d). To evaluate robustness against overfitting in this small sample, we applied nested leave-one-out cross-validation (LOOCV). Under cross-validation, the delta relative-power model retained a robust held-out AUC of 0.828, with a sensitivity of 0.82 and a specificity of 0.67 (Fig. 5e). Models based on relative alpha power showed poorer cross-validated performance (held-out AUC = 0.586–0.616), and a combined model did not outperform delta relative power alone (held-out AUC = 0.727), indicating that alpha did not improve prognostic performance beyond delta.

To assess whether P30 delta relative power could stratify animals into distinct survival trajectories, we performed Kaplan–Meier survival analysis using a median split. Mice with P30 delta relative power above the median showed significantly poorer survival than those below the median (log-rank P = 0.0021; Fig. 5f). This result indicates that early delta elevation identifies animals destined to develop more severe outcomes, rather than merely reflecting generic Csnk2b-related brain dysfunction.

We further evaluated potential translational utility using decision-curve analysis (DCA). Across clinically relevant risk thresholds above approximately 20%, the delta relative-power model provided a significantly higher net benefit compared with the alpha relative-power model, as well as the “treat-all” and “treat-none” reference strategies (Fig. 5g). These results support the prognostic value of P30 delta relative power for early identification of high-risk animals, while acknowledging that external validation is required before clinical translation.

To test the spatial consistency of the prognostic signal, we repeated the primary prediction analyses using the hippocampal channel (Ch1). P30 relative delta power from Ch1 yielded a cross-validated AUC of 0.707, and DCA again showed superior net benefit compared with alpha-based models (Supplementary Fig. 2b, c). Prognostic accuracy was moderately lower for Ch1 than Ch2, consistent with regional heterogeneity of this early risk marker. We note that these analyses were performed within the same experimental cohort and therefore do not constitute fully independent external validation.

### Functional dissociation: Delta and Alpha power mediate distinct phenotypic domains

To dissect the distinct biological correlates of the P30 EEG signatures identified above, we characterized developmental and behavioral phenotypes across wild-type (WT), non-survivor (NS), and long-term survivor (SV) mice. At P30, NS mice exhibited significantly lower body weight compared with WT littermates, whereas SV mice showed an intermediate phenotype (Fig. 6a). In the three-chamber social test at P42, basic sociability during Phase 2 was comparable across all groups; however, in Phase 3, NS mice displayed a selective and significant impairment in social novelty preference relative to WT controls (Fig. 6b, c). No intergroup difference in total locomotor distance was detected in the open-field test at P35 (Fig. 6d). In the elevated plus maze at P36, NS mice spent a significantly larger fraction of time in the open arms, a finding consistent with reduced anxiety-like behavior or increased risk-taking propensity (Fig. 6e).

**Figure 6.**
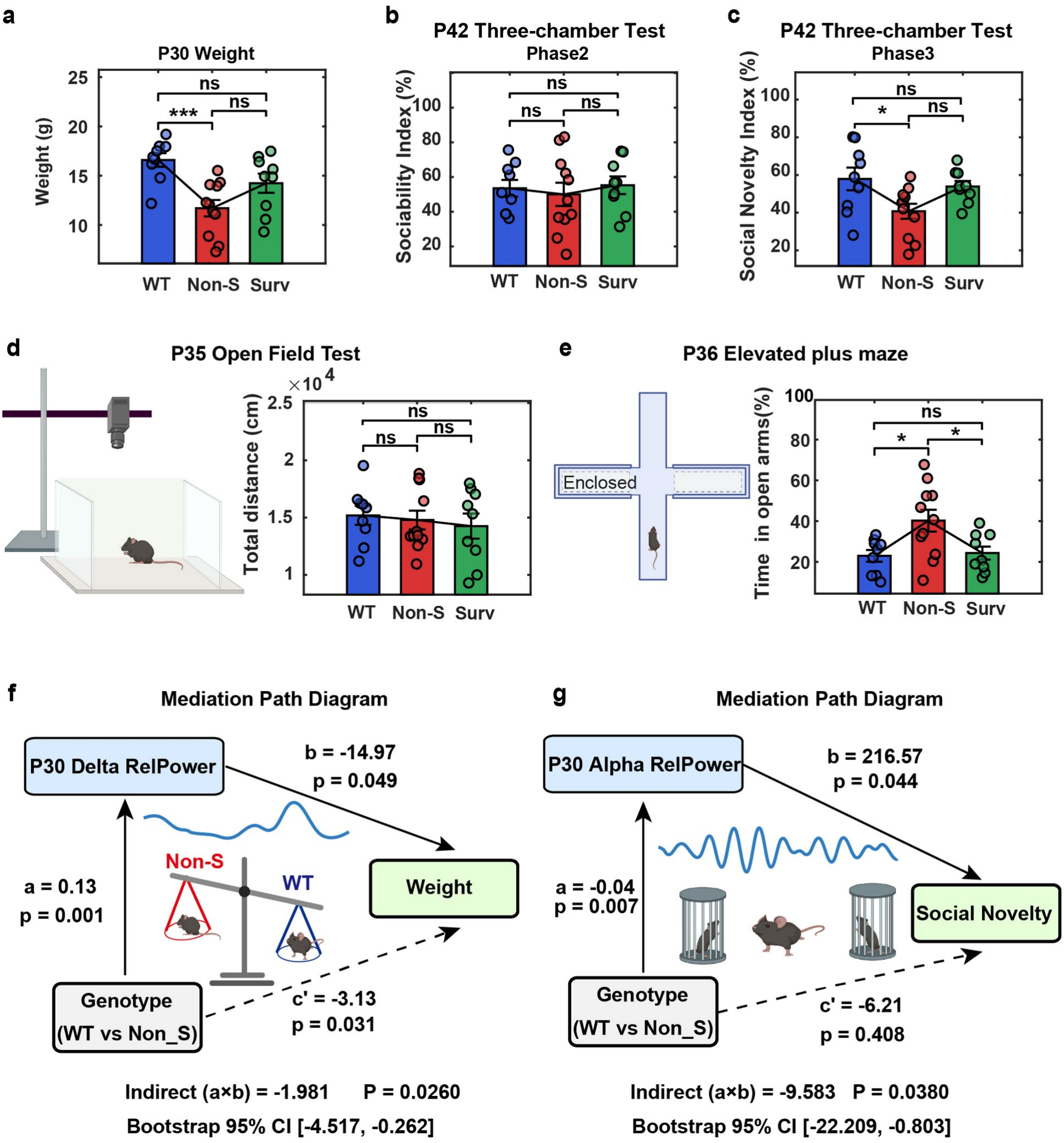
Behavioral phenotyping and exploratory mediation analyses showing functional dissociation of P30 delta and alpha signatures. a, Body weight measured at P30. b,c, Sociability index (phase 2) and social novelty preference index (phase 3) assessed by the three--chamber social interaction test at P42. d, Total travel distance in the open--field test at P35. e, Percentage of time spent in open arms in the elevated plus maze at P36. f,g, Bootstrap mediation path diagrams. Mediation analyses were restricted to the comparison between wild-type (WT) and non-survivor (NS) mice.P30 delta relative power partially mediates the genotypic effect on P30 body weight. P30 alpha relative power mediates the genotypic effect on social novelty preference. WT, wild-type; NS, non-survivors; SV, survivors. *P < 0.05, ***P < 0.001; ns, not significant. Mediation analyses are exploratory and do not establish causal pathways.

To evaluate whether P30 oscillatory signals statistically linked these phenotypic outcomes to genotype, we performed exploratory bootstrap mediation analyses restricted to WT versus NS comparisons. Strikingly, we identified two separate indirect pathways, revealing a clear functional dissociation. P30 delta relative power served as a significant partial mediator for the genotypic effect on P30 body weight (Fig. 6f), while P30 alpha relative power mediated the genotypic effect on social novelty preference (Fig. 6g).

Notably, we performed complementary mediation analyses for elevated plus-maze outcomes between WT and NS mice, yet no consistent EEG mediator was recovered. Furthermore, mediation testing within the heterozygous mutant subpopulation (NS vs. SV) failed to identify any stable EEG oscillatory marker accounting for behavioral differences between these two subgroups. Collectively, these exploratory analyses suggest that early delta and alpha EEG signatures are associated with discrete downstream physiological and cognitive phenotypes in high-risk mice: delta coupling with growth impairment, and alpha coupling with social recognition deficits. The tested EEG signals, however, did not reliably explain all observed behavioral contrasts. Importantly, all mediation analyses are exploratory and cannot establish definitive causal relationships.

## Discussion

This study began from a design question rather than a disease question. What is reported as the phenotype of Csnk2b^+/−^ is, by construction, the phenotype of the Csnk2b^+/−^ that survive to the sampling age. The two are not the same object, and the difference between them can be measured. Recording the same animals repeatedly before attrition occurred turned that difference into three quantities: an effect size lost (delta d 1.07→0.62), a mortality rate at which detection fails (roughly 30–40% for d 0.8–1.0), and a phenotype that is present early enough to be read before the loss (relative delta power at P30). Any model with documented pre-sampling mortality should be phenotyped prospectively, because the alternative is to report the survivors and call them the genotype.^6,8^

The two electrophysiological signatures behave differently under this design, and the difference is informative. Relative alpha power is reduced across the whole mutant cohort and is detectable at both adult time points, although at P90 it no longer survives correction once the sample has thinned; it is a genotype-wide deficit that cross-sectional sampling can find, at a price in power.^29,30^ Relative delta power is elevated in the mutant cohort as a whole, but it is carried by the animals whose disease proves fatal and is absent from adult survivors. Cross-sectional sampling therefore does not merely weaken the delta signal—it removes precisely the animals in which the disease reached its only non-arbitrary severity endpoint. The two signatures also map onto different phenotypic domains: alpha onto social novelty preference, delta onto somatic growth. Behavioural severity is heterogeneous across these domains—an animal may show social impairment without anxiety-like behaviour, or the reverse—so no behavioural composite orders severity without arbitrary weighting; survival requires none, which is why lethality rather than a behavioural score is the severity criterion used here. Whether that separation reflects distinct pathophysiological processes or two readouts of one systemic state is unresolved, and we do not treat the mediation estimates as evidence either way.

The physiology of the delta signal is consistent with what is known about the terminal state in these models, though it does not identify it. In Csnk2b^+/−^ and related early-lethal lines, the period preceding death is marked by seizure clustering, respiratory irregularity and a diffuse slow background. ^11,18,31^ Relative delta power is the spectral expression of that diffuse slow activity; an elevation that precedes death by weeks is what a breakdown of fast cortical organisation would look like before it becomes clinically evident.^32^ The signal matches the diffuse slow background reported in the terminal phase of these models and in SUDEP series,^19,31^ and the same slow-background logic underlies several quantitative EEG markers of impending deterioration in clinical epilepsy.^19,20^ This convergence supports a reading of delta as a state marker of the pre-terminal period; it does not establish that delta elevation causes death, and our data cannot separate a marker of incipient failure from a contributor to it.

The mediation results place the two signatures in different phenotypic domains but leave direction open. Delta’s indirect path runs to body weight, alpha’s to social novelty preference; the direct effect remains significant for weight and vanishes for social novelty, which is the pattern expected when a mediator carries most of the association.^33,34^ Two features argue for caution. Genotype, mediator and outcome were not measured in a temporal order that permits causal inference, and the analysis is restricted to WT versus NS, so the SV stratum—which lacks the delta elevation—does not inform the estimates. We report them because they show that the two signatures are not redundant readouts of one another, and because the weight pathway is the one a somatic mechanism would predict; we do not report them as demonstrations of mechanism.

The quantitative result is the part of this work that transfers beyond the line. At 40% mortality, an effect of d = 1.0 retains under 80% of its full-cohort magnitude in the survivors who remain; at 30% mortality, power to detect d = 0.8 falls below 50%. Both figures come from resampling the empirical P30 distributions with phenotype-coupled mortality, and both are reproduced by the observed restriction series for delta (1.07→0.62), with alpha, the genotype-wide control, attenuating in parallel (0.84→0.41). A laboratory that samples this genotype at P90 without recording earlier will observe a delta effect roughly half the size of the one that exists, and will do so with the smaller sample that survival leaves; the same arithmetic applies to any model in which the sampled stratum is selected on the outcome. ^8,9^ The paradigm claim is general; the marker claim is not—relative delta power at P30 is a candidate marker in this cohort and in this seizure-and-mortality context, and its value elsewhere is an empirical question.

Four constraints bound the claims of this study. First, prediction was established within this cohort under nested cross-validation rather than in an independent cohort;^35,36^ external validation is the next experiment, not a caveat on this one. Second, the mediation analysis lacks temporal ordering and involves small strata (n = 9 and 11), so the indirect effects are descriptive. Third, the cause of death was not ascertained—animals were found dead and were not monitored at the time of death—so the terminal state is inferred from preceding recordings rather than directly observed. Fourth, the analogy between relative delta power and the diffuse slow background of the pre-terminal phase remains a physiological interpretation and was not directly demonstrated by these recordings.

Beyond these specific constraints, the broader methodological lesson translates into three practices. Phenotype before attrition: where mortality is expected before the planned sampling age, at least a subset of animals should be measured early and repeatedly, and survival should be recorded as an outcome rather than as an exclusion. Report the sampled stratum: report the number entering the study, the number alive at each measurement, and the effect estimate at each restriction, since the restriction series is the direct evidence that attrition matters. Distinguish the two claims: that sampling after attrition biases the phenotype estimate is generic and demonstrable in any suitable model; ^6,8^ that a particular signal predicts death is specific, cohort-bound, and requires external validation before it is used. Applied to this line, the practical consequence is that relative delta power at P30 identifies animals at risk of early death in this cohort with reasonable discrimination, and that a cross-sectional study at P90 would have reported a smaller and less certain effect without knowing why. The broader consequence is methodological: a phenotype measured only in survivors is a phenotype of survivors, and the size of that error is measurable in advance.

## Conclusions

In this study, we demonstrate that survivorship bias is not merely a theoretical statistical concern, but a measurable distortion with a quantifiable cost in preclinical phenotyping. Using early longitudinal ECoG, we empirically separated a stable, genotype-wide alpha reduction from a mortality-coupled delta elevation that is no longer detectable in adult survivors. Quantifying this bias—a 42% attenuation of the delta effect once the cohort is restricted to P150 survivors (d = 1.07 → 0.62), together with the erosion of statistical power at high mortality rates—provides a framework applicable to any disease model with early attrition.^6,8^ P30 relative delta power is a promising presymptomatic biomarker within this cohort and context. The broader conclusion, however, is methodological: preclinical models with early lethality must be assessed prospectively, capturing the vulnerable cohort before it is lost. To accurately map the trajectory of a disease, we must measure the animals that die, not only the ones that survive.

## Methods

### Animals and study design

Csnk2b^+/−^ mice were generated by CRISPR-Cas9-mediated deletion of exon 3, producing an 841-bp deletion.^18^ Homozygous deletion is embryonically lethal;^10^ heterozygous mutants and wild-type (WT) littermates were included in this study. All experimental procedures were reviewed and approved by the Institutional Animal Care and Use Committee of Songjiang Hospital Affiliated to Shanghai Jiao Tong University School of Medicine under protocol “ACE-004-2025”. Mice were housed under specific pathogen-free conditions. Both sexes were included. Genotype-by-sex interactions were not statistically significant for the reported ECoG metrics (all p>0.05; Supplementary Tables 1 and 2), so data from males and females were pooled; these tests do not formally rule out subtle sex-dependent effects.

A single cohort consisting of 10 WT and 22 Csnk2b^+/−^ mice was followed from birth to postnatal day (P) 150. After electrode implantation at P25–P26, three animals died before P30: one mutant died spontaneously, and one mutant plus one WT mouse died from surgical complications. The final recording cohort therefore contained 9 WT and 20 mutant mice. Cross-sectional analyses at P60 and P90 included animals that remained alive and had usable recordings at the respective time point. Longitudinal analyses included all animals with at least one valid ECoG recording. Mutants within the recording cohort were classified as survivors (n = 9) or nonsurvivors (n = 11) according to survival status at P150. All longitudinal analyses starting at P30 are conditional on survival to the first recording time point. Animals that died on a recording day contribute that day’s recording but not the subsequent survival count; one mutant died on the P90 recording day and one mutant missed the P60 session, so recorded and surviving numbers differ by one at those ages.

### Electrode implantation and ECoG recording

Under isoflurane anesthesia, mice were secured in a stereotaxic frame, and the skull was exposed via scalp incision. Four burr holes were drilled for screw fixation, and a four-channel electrode assembly (Bio-Signal Technologies, model 2623) was anchored using dental cement. Epidural recording sites were positioned over the left posterior cortex, overlying the hippocampal region (Channel 1; anteroposterior −2.0 mm, mediolateral +1.5 mm relative to bregma), and the right prefrontal cortex (Channel 2; anteroposterior +2.0 mm, mediolateral −1.5 mm). Reference and ground wires were placed 1.5 mm posterior to lambda at mediolateral +1.5 mm and −1.5 mm, respectively.^25^ Channel 1 was a cortical surface epidural recording and was not a direct hippocampal recording.

Following 3–5 days of postoperative recovery and 1 hour of habituation inside the recording chamber, ECoG signals were acquired for 6–8 hours in freely moving mice using a Medusa recording system (Bio-Signal Technologies). Signals were sampled at 1000 Hz, with online band-pass filtering set to 0.5–100 Hz and a 50-Hz notch filter applied during acquisition.

### Signal processing and spectral analysis

Raw EDF-format ECoG signals were downsampled to 250 Hz and segmented into 60-minute epochs. The first hour of each recording was discarded to exclude acclimation-related transient activity. Selected resting-state segments from Channel 1 and Channel 2 were filtered offline using multi-notch filters targeting 50 Hz and its harmonics, combined with a fourth-order Butterworth band-pass filter spanning 0.5–100 Hz. The offline filtering step standardized noise removal across recordings.

Power spectral density was estimated using Welch’s method with a 256-point window, 128-point overlap, and 256-point fast Fourier transform.^37^ Frequency bands were defined as delta (1–4 Hz), theta (4–8 Hz), alpha (8–13 Hz), beta (13–30 Hz), and gamma (30–80 Hz). Band power was calculated from spectral density values within each frequency band. Relative power was defined as band power divided by the total power from 1 to 80 Hz. Interchannel coherence and phase–amplitude coupling (PAC) were also calculated to assess network synchronization; PAC analysis followed established published approaches,^38^ with additional algorithmic details provided in the Supplementary Methods.

### Statistical analysis

All electrophysiological metrics were analysed separately for Channel 1 and Channel 2. All statistical tests were two-sided, and p < 0.05 was used as the nominal threshold for significance. Benjamini–Hochberg false discovery rate (FDR) correction was applied across the full set of 23 ECoG metrics, with q < 0.05 indicating FDR-adjusted statistical significance.^39^The 23 metrics were, per channel: absolute and relative power in the delta, theta, alpha, beta and gamma bands (10), interchannel coherence in the same five bands (5), approximate entropy (1), Hurst exponent (1), and six phase–amplitude coupling pairs (delta–beta, delta–gamma, theta–beta, theta–gamma, alpha–beta, alpha–gamma).

#### Cross-sectional analyses

WT mice and mutants available at P60 or P90 were compared using Welch’s t tests. At P30, WT mice, mutant survivors, and mutant nonsurvivors were compared using one-way analysis of variance followed by Tukey’s multiple-comparison test. Effect sizes are reported as Cohen’s d. For the survivor-restriction analysis, P30 mutant–WT effect sizes were recalculated after restricting the mutant baseline dataset only to animals surviving to P60, P90, P120, or P150; baseline WT measurements served as the fixed reference.

#### Longitudinal analyses

Linear mixed-effects models were constructed as Value ∼ Group × Time + (1 | AnimalID), where Group and Time were treated as fixed effects and AnimalID as a random intercept.^40,41^ Models were fitted using fitlme in MATLAB with maximum likelihood estimation and Satterthwaite’s approximation for degrees of freedom.^42^ FDR correction was applied across all electrophysiological metrics. These models retain valid observations from animals that subsequently die; however, inference under the missing-at-random assumption cannot fully eliminate bias introduced by informative mortality-related dropout.^41,43^

#### Survival and prediction analyses

Kaplan–Meier survival curves were compared using log-rank tests.^44^ Receiver operating characteristic curves were generated using the perfcurve function implemented in MATLAB, and optimal cutoffs were selected by maximizing the Youden index.^45^ Nested leave-one-out cross-validation was adopted for internal performance assessment; all feature selection and threshold optimization steps were performed strictly within training folds to avoid data leakage.^46^ Bootstrap resampling with 2000 iterations was used to estimate 95% confidence intervals.^47^ Decision curve analysis (DCA) compared model net benefit across a range of threshold probabilities.^48^ In this preclinical cohort, DCA results are interpreted as exploratory and do not constitute evidence of clinical utility. Prediction analyses were restricted to the 20 mutants with complete baseline ECoG recordings and confirmed survival outcomes at P150.

#### Monte Carlo simulations

We performed 1000 Monte Carlo iterations, where simulated baseline distributions were parameterized using empirical means and standard deviations calculated from P30 WT and mutant ECoG datasets. Simulations systematically varied the underlying true effect size (Cohen’s d, 0.2–1.4) and mortality rate (10%–60%). Death status was assigned probabilistically using a logistic function of deviation from the WT mean: higher delta power or lower alpha power was associated with elevated mortality risk. Surviving simulated mutants were then compared with WT animals to quantify effect-size retention and statistical detection power. These simulations test specific phenotype-dependent mortality mechanisms and do not define a universal mortality threshold independent of sample size, underlying effect size, and selection mechanism.

#### Mediation analysis

Bootstrap mediation analyses were performed to evaluate whether P30 oscillatory power statistically mediated the relationship between genotype and selected phenotypic outcomes.^33,34^ Mediation analyses were restricted to pre-specified comparisons between wild-type mice and mutant non-survivors. The analyses were exploratory and not designed to establish causal mediation.

## AI disclosure

ChatGPT (OpenAI) was used to assist with language editing and manuscript organization. The authors independently reviewed and verified all scientific content, analyses, interpretations, and take full responsibility for the manuscript.

## Data availability

Source Data for Figs. 1–6 are provided with this paper. Raw data are available from the corresponding author upon reasonable request.

## Code availability

The MATLAB code used for the statistical analyses and data panels of Figs. 1–6 is deposited in figshare (DOI: 10.6084/m9.figshare.35315677) and cited in the reference list. It runs under MATLAB R2018b with the Statistics and Machine Learning Toolbox and is distributed under the MIT licence.

## Acknowledgements

This work was supported by the Autism Research Special Fund of Zhejiang Foundation For Disabled Persons (Grant No. 2025005 to X.W.).

## Author contributions

X.W. designed the study, performed the experiments, analyzed the data, and wrote the manuscript. Y.Y. and Y.H. performed mouse breeding and genotyping. Y.Z. provided administrative support. Z.Q. provided conceptual guidance and early funding support. All authors reviewed and approved the manuscript.

## Reporting summary

Further information on research design is available in the Nature Portfolio Reporting Summary linked to this article.

