## Supplementary Information for "Survivorship bias removes a mortality-coupled delta-power signature from adult cohorts of Csnk2b-haploinsufficient mice"

**Supplementary Table 1. P60 ECoG: Genotype and Sex effects.**

| **Metric** | **p (Genotype)** | **p (Sex)** | **p (Interaction)** |
| --- | --- | --- | --- |
| Delta Coherence | 0.589 | 0.414 | 0.125 |
| Gamma RelPower | 0.866 | 0.466 | 0.238 |
| Alpha Power | 0.017 | 0.148 | 0.337 |
| Theta Power | 0.324 | 0.169 | 0.388 |
| Gamma Power | 0.852 | 0.786 | 0.467 |
| Theta RelPower | 0.176 | 0.253 | 0.493 |
| Gamma Coherence | 0.228 | 0.615 | 0.522 |
| Theta Coherence | 0.332 | 0.573 | 0.592 |
| Hurst Exponent | 0.225 | 0.261 | 0.618 |
| Beta RelPower | 0.763 | 0.325 | 0.657 |
| Beta Coherence | 0.226 | 0.666 | 0.704 |
| pac Alpha-Beta | 0.366 | 0.785 | 0.721 |
| Delta RelPower | 0.083 | 0.509 | 0.730 |
| Beta Power | 0.937 | 0.133 | 0.756 |
| Theta-Beta PAC | 0.280 | 0.786 | 0.769 |
| Delta-Beta PAC | 0.289 | 0.825 | 0.848 |
| Alpha RelPower | 0.003 | 0.580 | 0.878 |
| Delta Power | 0.097 | 0.633 | 0.890 |
| Alpha Coherence | 0.065 | 0.705 | 0.891 |
| Approx Entropy | 0.679 | 0.349 | 0.894 |
| Theta-Gamma PAC | 0.319 | 0.852 | 0.936 |
| Alpha-Gamma PAC | 0.346 | 0.884 | 0.967 |
| Delta-Gamma PAC | 0.307 | 0.968 | 0.993 |

**Supplementary Table 2. P90 ECoG: Genotype and Sex effects.**

| **Metric** | **p (Genotype)** | **p (Sex)** | **p (Interaction)** |
| --- | --- | --- | --- |
| Alpha RelPower | 0.005 | 0.136 | 0.171 |
| Alpha Power | 0.006 | 0.199 | 0.232 |
| Theta-Gamma PAC | 0.903 | 0.874 | 0.279 |
| Approx Entropy | 0.497 | 0.551 | 0.285 |
| Delta-Gamma PAC | 0.711 | 0.723 | 0.301 |
| Theta-Beta PAC | 0.456 | 0.479 | 0.319 |
| Hurst Exponent | 0.205 | 0.442 | 0.327 |
| Alpha-Gamma PAC | 0.768 | 0.923 | 0.337 |
| Delta Power | 0.468 | 0.937 | 0.377 |
| Delta-Beta PAC | 0.475 | 0.633 | 0.388 |
| Alpha-Beta PAC | 0.442 | 0.591 | 0.477 |
| Alpha Coherence | 0.257 | 0.876 | 0.563 |
| Beta RelPower | 0.878 | 0.997 | 0.574 |
| Beta Power | 0.671 | 0.951 | 0.631 |
| Gamma RelPower | 0.172 | 0.256 | 0.633 |
| Delta RelPower | 0.132 | 0.739 | 0.638 |
| Beta Coherence | 0.411 | 0.787 | 0.663 |
| Theta Coherence | 0.621 | 0.838 | 0.720 |
| Gamma Coherence | 0.169 | 0.366 | 0.785 |
| Theta Power | 0.423 | 0.502 | 0.861 |
| Theta RelPower | 0.806 | 0.351 | 0.901 |
| Gamma Power | 0.145 | 0.498 | 0.919 |
| Delta Coherence | 0.942 | 0.481 | 0.923 |

**Table Note for Supplementary Tables 1 and 2:**
Two-way ANOVA was performed to assess the main effects of Genotype and Sex, as well as their interaction on ECoG metrics. No significant Genotype × Sex interactions were observed at either P60 or P90 (all p > 0.05), justifying the pooling of male and female data for all subsequent analyses. Sample sizes: P60 (Table 1): Total N = 25; WT (4 males, 5 females), Csnk2b^+/−^ (8 males, 8 females). P90 (Table 2): Total N = 24; WT (4 males, 5 females), Csnk2b^+/−^ (8 males, 7 females). Metrics are sorted in ascending order of the interaction p-value.

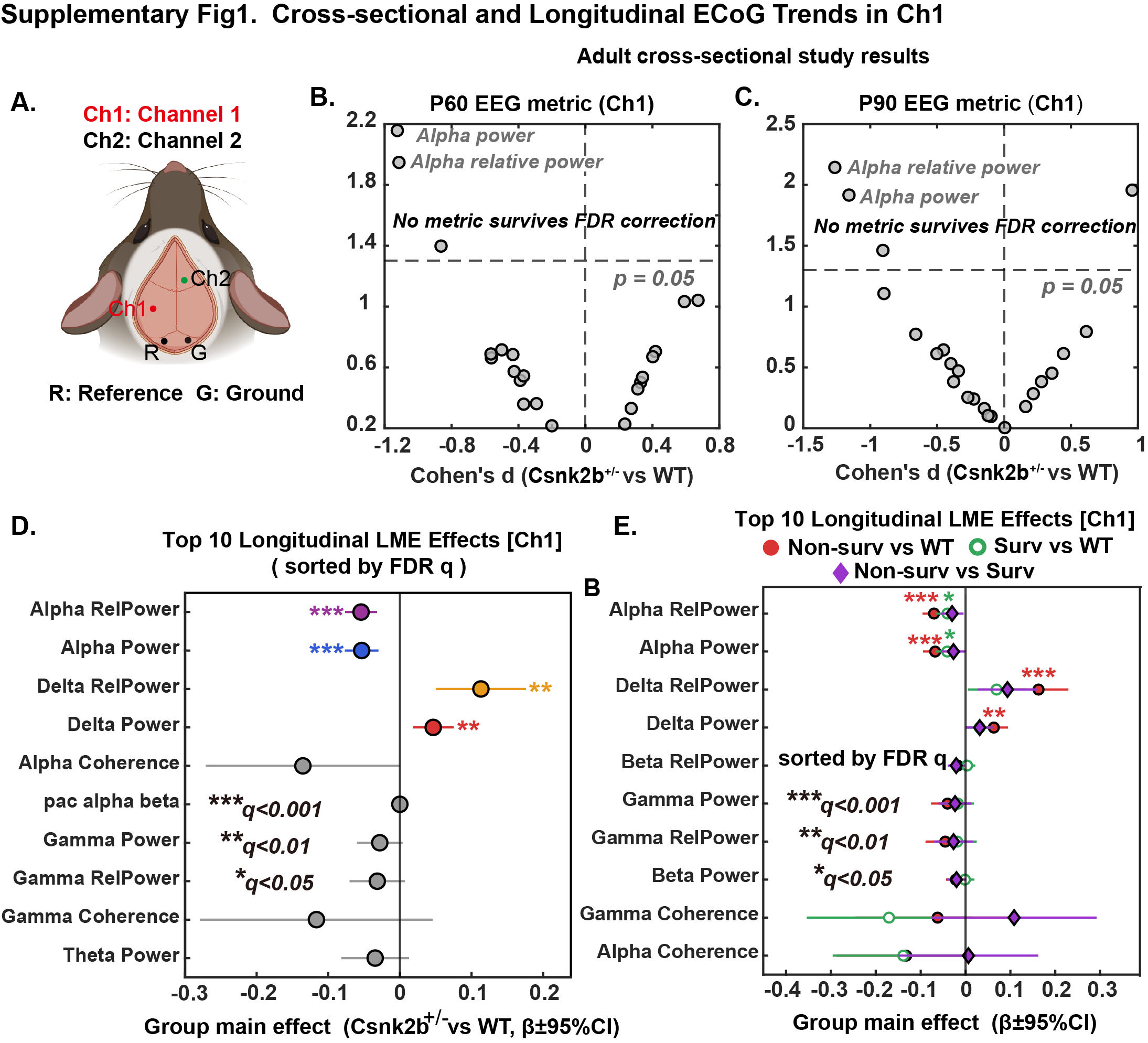

**Supplementary Fig1. Cross-sectional and longitudinal ECoG trends in the Ch1 (hippocampal) channel.**
**(A)** Schematic of electrode placement. Ch1 (red) was implanted over the left hippocampus, and Ch2 (black) was over the right prefrontal cortex.
**(B–C)** Volcano plots of ECoG metrics at P60 (B) and P90 (C) in Ch1. Notably, no metric survived FDR correction in either cross-sectional analysis.
**(D)** Forest plot of longitudinal LME Group main effects for the top 10 metrics (Ch1). Delta and alpha power (along with their relative powers) emerged as the most significant abnormalities across the lifespan (q < 0.05).
**(E)** Three-group retrospective comparison (Top 10 metrics, Ch1). Elevated delta relative power was exclusively driven by the non-survivor group, while alpha deficits were shared across both survivor and non-survivor mutants.

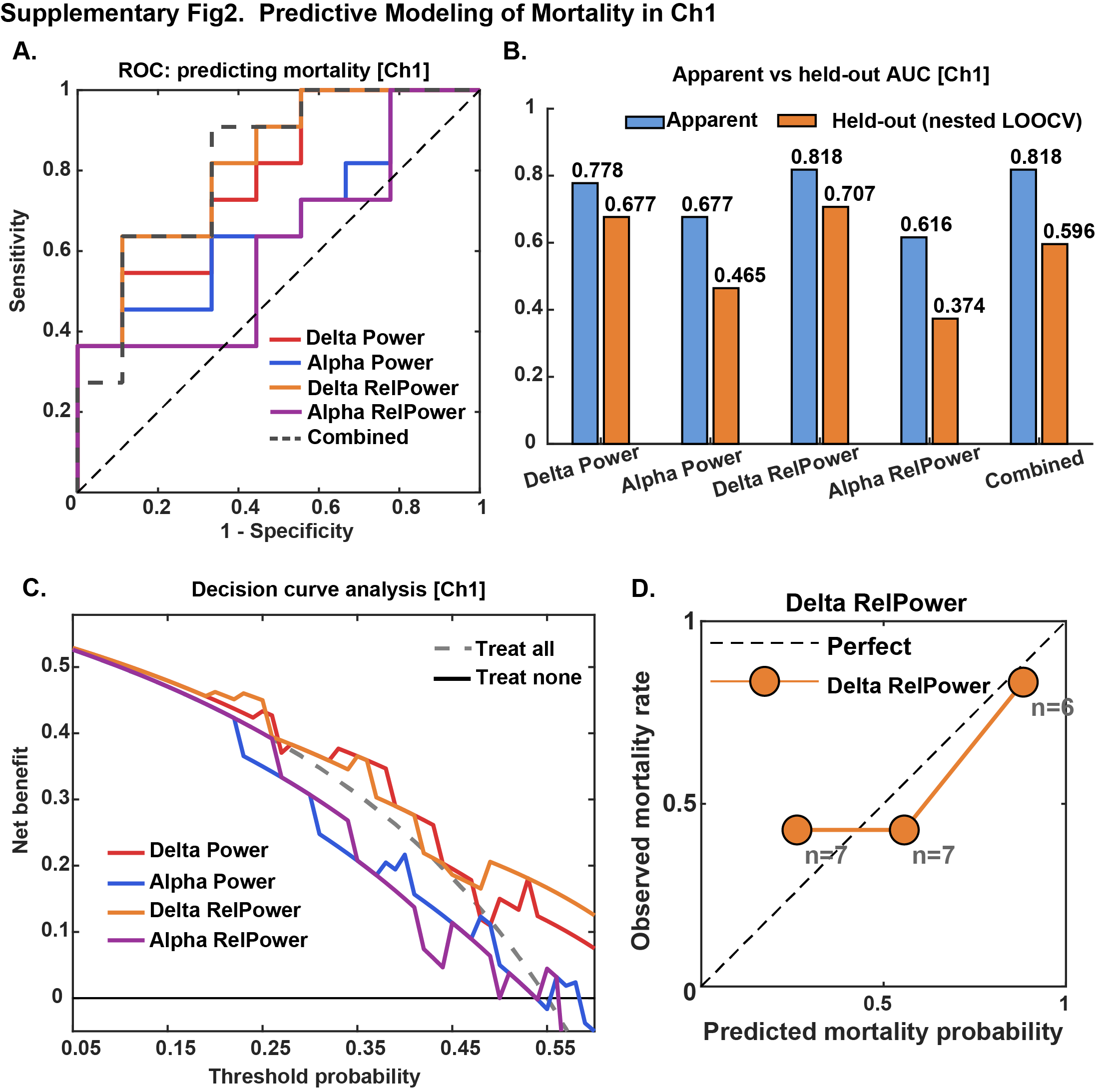

**Supplementary Fig2. Predictive modeling of mortality using P30 ECoG metrics in Ch1.**
**(A)** Receiver operating characteristic (ROC) curves for predicting mortality using P30 metrics from Ch1.
**(B)** Comparison of apparent (blue) and held-out (orange) AUCs via nested LOOCV. Delta relative power achieved the highest held-out AUC (0.707), outperforming alpha metrics and the combined model.
**(C)** Decision curve analysis (DCA) for the Ch1 prediction models. The delta relative power model provides a superior net benefit across a wide range of threshold probabilities.
**(D)** Calibration plot for the delta relative power model (Ch1), demonstrating reasonable agreement between predicted and observed mortality rates.

**Supplementary Methods**

**1. Sex Interaction Analysis**

To justify the pooling of male and female mice, a two-way ANOVA (Genotype × Sex) was performed for all primary ECoG metrics at both P60 and P90. No significant Genotype × Sex interaction was observed for any metric (all *p* > 0.05; see Supplementary Table 1 and Supplementary Table 2). Furthermore, the main effect of sex was not significant for the majority of metrics. Therefore, male and female data were combined for all subsequent cross-sectional, longitudinal, and predictive analyses.

**2. Channel Selection Strategy and Regional Consistency**

Epidural recordings were obtained from the left hippocampus (Ch1) and right prefrontal cortex (Ch2). To justify the use of Ch2 in the main figures, we systematically evaluated the data from both channels:

**Cross-channel Correlation:** Preliminary single-channel analyses revealed a high degree of cross-correlation (Pearson's *r* ≈ 0.8) between Ch1 and Ch2 for the primary oscillatory power metrics across development.

**Directional Consistency:** The core phenotypes (elevated delta power and reduced alpha power in non-survivors) were spatially consistent. The longitudinal LME models and three-group retrospective stratifications in Ch1 yielded identical directional trends to those in Ch2 (see Supplementary Figure S1).

**Predictive Performance:** For the mortality prediction models, we evaluated the performance of averaged signals, Ch1, and Ch2 independently. The right PFC (Ch2) yielded the highest held-out AUC (0.828) compared with Ch1 (0.707) and the combined average, indicating that the prefrontal network provides the most robust predictive signal (see Supplementary Figure S2).

**3. Detailed Phase–Amplitude Coupling (PAC) Formulation**

Phase–amplitude coupling (PAC) was quantified using the modulation index (MI) methodbased on the Kullback-Leibler (KL) divergence.Phase-frequency bands were delta, theta, and alpha; amplitude-frequency bands were beta and gamma. For each phase–amplitude pair, the phase signal and amplitude signal were band-pass filtered using a fourth-order Butterworth filter. The amplitude envelope was extracted via the Hilbert transform, and the instantaneous phase was obtained from the Hilbert transform of the phase-band signal. The phase range [−π, π] was divided into 18 bins. The mean amplitude envelope within each phase bin was normalized to a probability distribution p. PAC strength was defined as the Kullback–Leibler (KL) divergence between p and a uniform distributionu, normalized by log(N)with N=18：

$$\mathrm{MI}=\frac{D_{\mathrm{kl}}(p,u)}{\mathrm{logN}}$$

Six phase–amplitude pairs were analysed: delta–beta, delta–gamma, theta–beta, theta–gamma, alpha–beta and alpha–gamma.

**4. Detailed Predictive Modeling and Nested LOOCV**

To obtain an unbiased estimate of out-of-sample performance and strictly prevent data leakage, we implemented a rigorous nested leave-one-out cross-validation (LOOCV) framework using MATLAB (fitglm function).

For each iteration of the outer loop (1 out of 20 mice held out as the test set):

**Inner Loop** (Training folds): The remaining 19 mice were used to determine the direction of effect, fit the logistic regression model, and select the optimal cutoff probability (Youden index) via ROC analysis.

**Outer Loop** (Test fold): The held-out mouse was predicted using only the model parameters and cutoff derived from the training folds.

**Performance Evaluation:** The held-out AUC, sensitivity, and specificity were calculated by aggregating the predictions from all 20 outer loop iterations.

Decision Curve Analysis (DCA) was performed using the held-out predicted probabilities to calculate the net benefit across a threshold probability range of 0.05 to 0.60:

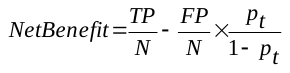
,

where *p_t_* is the threshold probability.

**5. Monte Carlo Simulation Algorithm**

To generalize the impact of survivorship bias, we built a probabilistic model based on the empirical P30 distributions:

**Simulated Cohorts:** At each simulation iteration (1000 iterations total), WT and Csnk2b+/− distributions were simulated using the empirical means and standard deviations of the P30 delta and alpha power data.

**True Effect Induction:** A true effect size (Cohen’s d from 0.2 to 1.4) was introduced into the Csnk2b+/− cohort. Delta power was simulated to increase (death direction = +1) and alpha power to decrease (death direction = -1) in mice destined to die.

**Probabilistic Mortality:** For a given mortality rate (10% to 60%), each simulated mutant was assigned a death probability using a logistic function of its deviation from the WT mean:

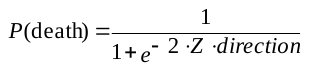
,

where Z is the standardized z-score of the EEG metric. Individuals were sampled without replacement based on these probabilities to form the "surviving Csnk2b+/−" subset.

**Effect Attenuation:** The observed Cohen’s d was recalculated between the surviving KO subset and the WT group, and the statistical detection power was calculated using a two-sample t-test. This simulated the exact statistical dilution caused by the progressive dropout of severely affected individuals.
